# Sensitivity of B-cell non-Hodgkin lymphoma to pharmacological METTL3 inhibition

**DOI:** 10.64898/2026.12.01.768539

**Authors:** Nicolas Munz, Alberto J. Arribas, Marcin Herok, Elena Bochenkova, Luciano Cascione, Sara Napoli, Amedeo Caflisch, Francesco Bertoni

**Affiliations:** Institute of Oncology Research (IOR), Faculty of Biomedical Sciences, USI, Bellinzona, Switzerland; SIB Swiss Institute of Bioinformatics, Lausanne, Switzerland; Department of Biochemistry, University of Zurich, Zurich, Switzerland; Oncology Institute of Southern Switzerland (IOSI), Ente Ospedaliero Cantonale (EOC), Bellinzona, Switzerland

**Keywords:** METTL3, N6-methyladenosine, UZH2, diffuse large B-cell lymphoma, marginal zone lymphoma, PI3K inhibitors, drug resistance

## Abstract

The RNA methyltransferase METTL3 represents a potential therapeutic target in B-cell malignancies. We investigated the METTL3 inhibitor UZH2 in diffuse large B-cell lymphoma (DLBCL) and marginal zone lymphoma (MZL). Germinal center B-cell-like DLBCL cell lines were significantly more sensitive than activated B-cell-like models (median IC50, 20 µM versus 76 µM; p = 0.0044). UZH2 reduced mRNA N6-methyladenosine levels and exhibited antiproliferative activity in parental and drug-resistant MZL models. In selected MZL models, UZH2 also enhanced the activity of PI3K-targeted regimens. These findings suggest a therapeutic role for METTL3 inhibition in B-cell lymphomas.

---

N6-methyladenosine (m6A) is the most prevalent internal modification of messenger RNA (mRNA) and contributes to the regulation of RNA metabolism ^1^. Its deposition is mediated by a methyltransferase complex containing the “writers” methyltransferase-like 3 (METTL3) and methyltransferase-like 14 (METTL14), with METTL3 providing the catalytic activity ^1–3^. The modification can be removed by the “erasers” FTO and ALKBH5 ^1^. Recognition of m6A-modified transcripts by RNA-binding proteins, which act as “readers,” contributes to the regulation of mRNA stability, translation, alternative splicing, and intracellular localization ^1–3^.

Alterations in mRNA methylation have been implicated in malignant transformation and cancer cell survival, highlighting the m6A machinery as a potential therapeutic target ^1,4^. Selective METTL3 inhibitors have shown preclinical antitumor activity, supporting the therapeutic potential of targeting RNA methylation ^1,5–7^. Early clinical findings also support the feasibility of pharmacological METTL3 inhibition in patients with advanced malignancies ^8^.

The small molecule UZH2 is a potent, selective METTL3 inhibitor developed through structure-based medicinal chemistry at the University of Zurich ^6^. It has a biochemical METTL3 IC50 of approximately 5 nM and has demonstrated cellular target engagement and inhibition of m6A methylation ^6^. Although METTL3 has attracted growing interest in hematological malignancies, the pharmacological consequences of its inhibition in mature B-cell lymphomas remain poorly characterized. We therefore investigated UZH2’s antiproliferative activity in diffuse large B-cell lymphoma (DLBCL) and marginal zone lymphoma (MZL) models, including cell lines with acquired resistance to targeted therapies. We also examined its effects on cellular mRNA methylation and its potential to enhance the activity of B-cell receptor (BCR) signaling inhibitors.

## Materials and methods

### Cell lines

Lymphoma cell lines were cultured under the recommended conditions, as previously described ^9,10^. All media were supplemented with fetal bovine serum (10% or 20%) and penicillin-streptomycin-neomycin (≈5,000 units of penicillin, 5 mg/mL streptomycin, and 10 mg/mL neomycin; Sigma). Human cell line identities were confirmed by short tandem repeat DNA fingerprinting using the Promega GenePrint 10 System kit (B9510). Cells were periodically tested for mycoplasma using the MycoAlert Mycoplasma Detection Kit (Lonza).

### Compounds

UZH2 was produced at the University of Zurich, as previously reported ^6^. Idelalisib, copanlisib, and venetoclax were purchased from Selleckchem (Houston, TX, USA).

### In vitro cytotoxic activity

Cells were exposed to UZH2 (0.01–100 µM; five-point, 1/10 serial dilution) or vehicle (0.4% DMSO) at 37°C in a humidified atmosphere with 5% CO_2_. After a 72-hour incubation, cell viability was quantified using the MTT assay. Briefly, 20 μL of MTT reagent (3-[4,5-dimethylthiazol-2-yl]-2,5-diphenyltetrazolium bromide; 5 mg/mL in PBS, M-2128-5G, Sigma) was added to each well of a 96-well microplate containing cells. The plate was then incubated at 37 °C for 3 hours to allow viable cells to reduce MTT to formazan. After incubation, 50 μL of 25% sodium dodecyl sulfate (SDS, RDD040-1KG, Sigma-Aldrich) and 0.21% fuming HCl (1.00317.1000, Supelco) were added to each well to solubilize the insoluble purple formazan crystals, enabling spectrophotometric quantification. Absorbance was measured at 560 nm using a Cytation 3 microplate reader (BioTek, Winooski, VT, USA). Data were obtained from two independent experiments, each performed in technical triplicate, and were normalized to DMSO-treated controls. The IC50 values were calculated using a four-parameter logistic model on log-scaled doses (PharmacoGx R package ^11^). For combinations, cells were exposed to increasing concentrations of UZH2 (0.04–25 µM; five-point, 1/5 serial dilution) or idelalisib (0.04–25 µM; five-point, 1/5 serial dilution) alone or in combination, and to UZH2 (0.04–25 µM; five-point, 1/5 serial dilution) or copanlisib (0.008–5 µM; five-point, 1/5 serial dilution) plus venetoclax (0.0016–1 µM, five-point, 1/5 serial dilution) alone or in combination. Concentrations of idelalisib ^12^, copanlisib ^13^, and venetoclax ^14,15^ were chosen to be within what is achievable in the clinical setting. Cell proliferation was assessed at 72 hours using the MTT assay, as described above for single-agent activity. Concentration-response matrices were analyzed using the Chou-Talalay combination index and the multidimensional synergy of combinations (MuSyC) framework, which assesses treatment interactions affecting potency and efficacy, following previously reported protocols ^16^.

### m6A quantification

The m6A/A ratio in polyadenylated RNA was quantified by liquid chromatography-mass spectrometry at the Functional Genomics Centre Zurich, as previously described ^7^.

## Results and discussion

The compound exhibited heterogeneous activity, with IC50 values ranging from approximately 1 µM to more than 200 µM, with an overall median of 30 µM (Figure 1A). The most sensitive cell lines included the GCB-DLBCL models SU-DHL-5 (IC50, approximately 1 µM), SU-DHL-10 (3.2 µM), and OCI-LY7 (8.2 µM), whereas the ABC-DLBCL models OCI-LY10 (IC50 >100 µM) and HBL1 (>200 µM) were among the least sensitive. GCB-DLBCL models were significantly more sensitive to UZH2 than ABC-DLBCL models, with median IC50 values of 20 and 76 µM, respectively (n = 19 and eight; two-sided Mann-Whitney U test, p = 0.0044; Figure 1B). This approximately 3.8-fold difference suggests an association between DLBCL cell-of-origin classification and sensitivity to pharmacological inhibition of METTL3. However, the broad range of responses within both subtypes indicates that additional molecular determinants may contribute to drug sensitivity. The non-neoplastic lymphoblastoid cell line CB33 exhibited an IC50 of 15 µM, indicating that UZH2 activity was not restricted to malignant B cells in the models tested.

**Figure 1.**
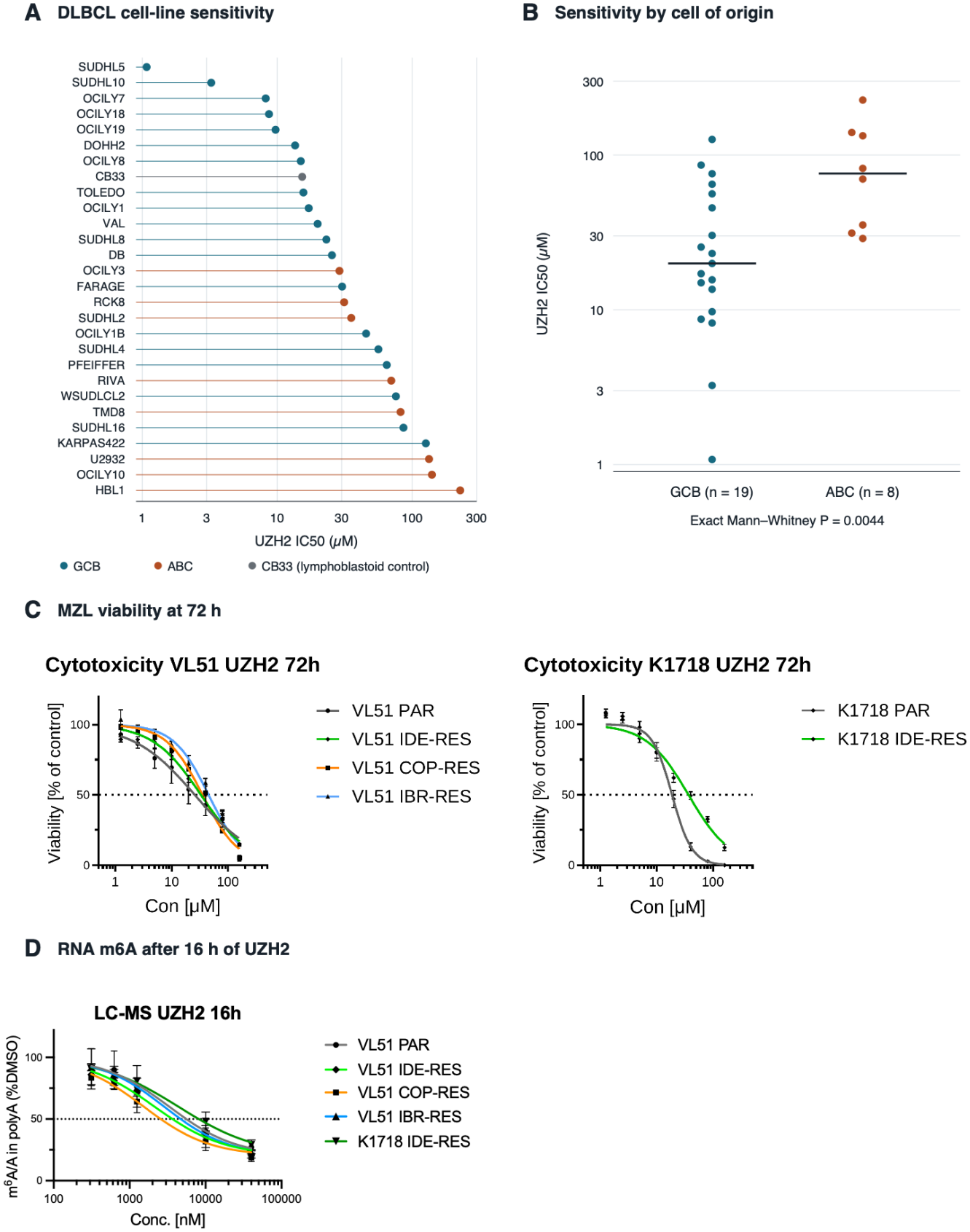
Antiproliferative and pharmacodynamic activity of UZH2 in B-cell lymphoma models. (A) Distribution of UZH2 IC50 values across 27 DLBCL cell lines, classified as GCB or ABC. Data represent two independent experiments, each performed in technical triplicate, and were normalized to vehicle-treated controls. (B) Comparison of UZH2 sensitivity between GCB- and ABC-DLBCL cell lines. Statistical significance was assessed using a two-sided Mann-Whitney U test. (C) UZH2 concentration-response viability curves in parental and drug-resistant VL51 and Karpas1718 MZL models. (D) Concentration-dependent reduction of m6A methylation in polyadenylated RNA following 16 hours of UZH2 treatment, measured by liquid chromatography-mass spectrometry.

We next evaluated UZH2 in the MZL cell lines VL51 and Karpas1718 and their derivatives with acquired resistance to Bruton tyrosine kinase (BTK) inhibitors (i) (VL51-Ibru ^16^), BTKi/PI3Kδi/BCL2i (Karpas1718-Ide ^17^), PI3Kδi (VL51-Ide ^18^), and PI3Ki/BCL2i (VL51-Copa ^19^). UZH2 reduced viability in parental VL51 and Karpas1718 cells, with IC50 values of 25.8 and 18.8 µM, respectively (Figure 1C). Activity was retained in resistant derivatives, although higher concentrations were required: IC50 values were 33 µM in VL51-Ide, 45 µM in VL51-Ibru, 35 µM in VL51-Copa, and 37 µM in Karpas1718-Ide.

To investigate cellular pharmacodynamic activity, m6A levels in polyadenylated RNA were quantified by liquid chromatography-mass spectrometry after 16 hours of UZH2 treatment. UZH2 induced a concentration-dependent reduction in m6A methylation in parental and resistant MZL models, with half-maximal inhibitory concentrations ranging from 1.5 to 4.4 µM (Figure 1D). These findings demonstrate inhibition of cellular RNA methylation at concentrations below those required to reduce viability by 50%. The separation between pharmacodynamic activity and antiproliferative potency is consistent with observations reported during the original characterization of UZH2 ^6^.

Because UZH2 retained activity in MZL models resistant to targeted agents, we investigated combinations with PI3K-targeted regimens. UZH2 plus idelalisib and UZH2 plus the copanlisib/venetoclax doublet were evaluated in parental VL51 cells and derivatives resistant to PI3K inhibition or PI3K- and BCL2-targeted agents. Combination analyses identified synergistic interactions between UZH2 and the tested regimens at selected concentrations (Figure 2). Favorable interactions were observed in parental and resistant MZL models, with improved treatment efficacy and/or potency. These findings suggest that pharmacological inhibition of RNA methylation may complement PI3K-targeted treatment in selected MZL contexts. However, the interactions were concentration- and model-dependent and do not establish universal synergy across treatment conditions.

**Figure 2.**
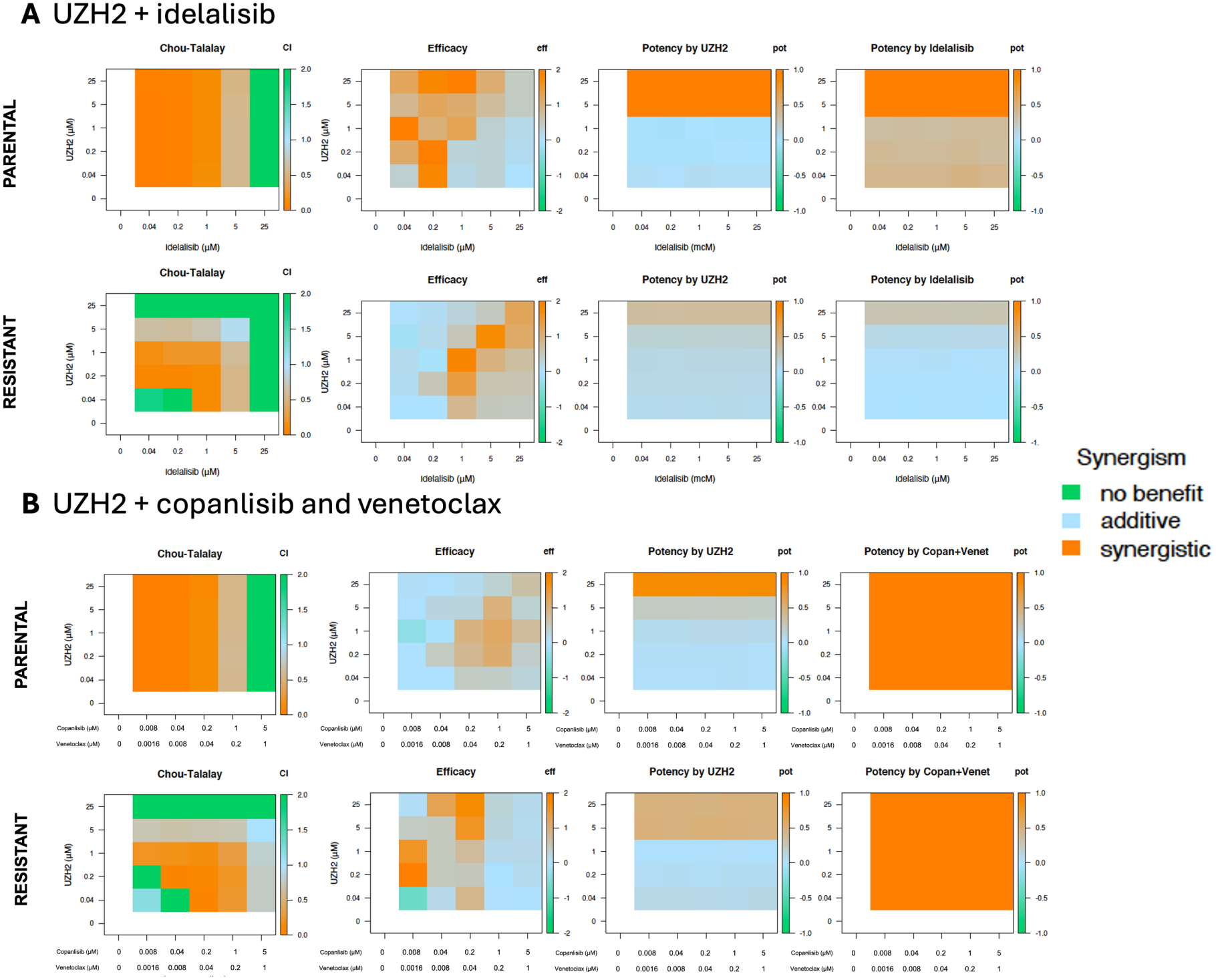
UZH2 combination activity in parental and resistant VL51 cells. Chou-Talalay and MuSyC analyses of UZH2 plus the PI3Kδi idelalisib in parental VL51 cells and VL51-Ide cells with acquired resistance to idelalisib (A), and UZH2 plus the PI3Kδ/αi copanlisib and the BCL2i venetoclax in parental VL51 cells and VL51-Copa cells with acquired resistance to PI3K- and BCL2-targeted agents (B). Drug interactions were evaluated using the Chou-Talalay combination index and MuSyC framework to assess concentration-dependent interactions and effects on combination efficacy and/or potency.

The greater sensitivity of GCB-DLBCL cell lines to UZH2 is of interest given the established role of METTL3-dependent RNA methylation in normal germinal center B cells. Genetic deletion of Mettl3 impairs germinal center maintenance, preferentially disrupts dark-zone-associated transcriptional programs, and reduces cell-cycle progression through mechanisms involving MYC mRNA regulation and oxidative phosphorylation ^20^. These findings and related observations ^21^ suggest that dependence on m6A-regulated proliferative programs may contribute to the differential sensitivity observed in our DLBCL models. Nevertheless, our pharmacological findings do not establish greater METTL3 dependency in GCB-DLBCL than in ABC-DLBCL.

The MZL experiments demonstrate that UZH2 inhibits cellular m6A methylation and retains antiproliferative activity in models with acquired resistance to BTK-, PI3K-, and BCL2-targeted treatments. The favorable interactions with PI3K-targeted regimens provide an additional rationale for investigating combinations in MZL. These findings remain distinct from the association between cell of origin and single-agent sensitivity observed in DLBCL.

Our pharmacological findings in DLBCL and MZL complement the antitumor effects reported following genetic silencing of METTL3 in lymphoid tumor cells ^4,22^. They also extend previous observations with the METTL3 inhibitor STM2457 in the chronic lymphocytic leukemia cell line HG3 (IC50, 6.5 µM) and the mantle cell lymphoma model Mino (23 µM) ^4^. The substantial difference between concentrations inhibiting m6A methylation and those reducing viability, together with the sensitivity of CB33 cells, warrants caution when interpreting target dependence and tumor selectivity.

In conclusion, the METTL3 inhibitor UZH2 exhibits antiproliferative activity in DLBCL and MZL models, with preferential sensitivity among GCB-DLBCL cell lines. In MZL models, UZH2 inhibits cellular RNA methylation, retains activity following acquired resistance to targeted therapies, and shows favorable interactions with selected PI3K-targeted regimens. These observations support further preclinical investigation of METTL3 inhibition in B-cell lymphomas.

## Acknowledgments

This work was partially supported by the Swiss National Science Foundation (SNSF 31003A_163232/1) and Swiss Cancer Research (KFS-4727-02-2019). During the preparation of this manuscript, the authors used OpenAI’s ChatGPT to assist with text drafting and editing and to support exploratory examination of author-generated datasets. The authors reviewed, edited, and verified the resulting content and analyses and take full responsibility for the manuscript.

## Author contribution

NM, AJA, MH, EB, and SN performed experiments. LC performed data mining. AC co-designed the research and provided resources. FB co-designed the research, interpreted the data, and wrote the manuscript. All authors reviewed and approved the final manuscript.

